# Expanded T-cell clones in atopic dermatitis lack the malignant program of cutaneous T-cell lymphoma

**DOI:** 10.64898/2026.12.23.776551

**Authors:** Robert Gniadecki, Vincent Piguet

## Abstract

Malignant T cells in early cutaneous T-cell lymphoma (CTCL) and reactive T cells in atopic dermatitis (AD) share a type-2 inflammatory program, which may explain the overlapping clinical and histopathological features of the two diseases. The occasional emergence of CTCL in patients with AD, particularly during immunosuppression, has prompted speculation that AD represents a premalignant continuum harboring pre-neoplastic clones. We integrated four public single-cell 5′ transcriptome datasets with paired αβ T-cell receptor (TCR) sequences into an atlas of 234,179 T cells (141,818 TCR-paired) from 40 patients with CTCL (mycosis fungoides, Sézary syndrome, erythrodermic CTCL), AD, psoriasis, chronic inflammatory erythroderma or healthy skin, and compared dominant clones with library-matched non-expanded T cells. Benign clonal expansion reproduced the *CD7* loss characteristic of CTCL. AD clones, however, lost *CD27* and acquired differentiated type-2/type-22 effector programs (*IL13*-positive, *IL13RA1*-negative). Malignant CTCL skin clones shared a conserved 69-gene proliferative and chromatin-remodeling program and proliferation-independent hypertranscription, neither of which was detected in AD. Malignant clones carried inferred aneuploidy and separated from benign T-cell manifolds, whereas AD clones showed neither copy-number alterations nor TCR similarity to malignant clonotypes. A six-gene clone-level classifier (*CD27*, *KIR3DL2*, *TOX*, *SATB1*, *CD7* and *DPP4*) distinguished malignant from benign clones with an AUROC of 0.978. Thus, expanded T-cell clones in AD are *CD7*-low, *CD27*-low type-2/type-22 effectors without detectable malignant or pre-malignant features, which makes them an unlikely origin of malignant transformation.

## Introduction

Cutaneous T-cell lymphomas (CTCL), primarily mycosis fungoides (MF) and Sézary syndrome (SS), are mature T-cell neoplasms involving the skin and blood. Diagnosis rests on clinical course, histology, immunophenotype and clonality.^1,2^ It remains challenging in early disease because the lymphoma closely mimics benign inflammatory dermatoses, including adult-onset atopic dermatitis (AD).^3^ This resemblance has been attributed to the type-2 inflammatory program adopted by malignant T cells and sustained by MHC class II-positive fibroblasts and dendritic cells in the skin niche.^4^

Beyond phenotypic mimicry, patients initially diagnosed with AD occasionally develop CTCL, mainly MF, often after immunosuppressive or type-2-directed therapy.^5–11^ Because the prevalence of atopy in CTCL matches that of the general population,^12^ it remains debated whether this association reflects *de novo* CTCL arising in the inflamed skin niche or exacerbation of pre-existing, misdiagnosed or concurrent CTCL. Reanalysis of pre-treatment biopsies supports both scenarios.^7^ Cases that lacked histological or molecular features of lymphoma before treatment^13,14^ suggest either that a pre-existing malignant clone lay below the limit of detection or that AD and CTCL share an early pathogenic continuum.

Clonal T-cell expansions occur frequently in chronic benign dermatoses, which raises the question of whether certain inflammatory states represent pre-neoplastic cutaneous T-cell lymphoid dyscrasias.^15,16^ Established CTCL biomarkers, including *KIR3DL2* in blood staging^17^ and *TOX*, *DNM3*, *TWIST1* and *PLS3* in early skin disease,^18–20^ separate CTCL from benign inflammation. Bulk tissue and whole-blood assays, however, average signals across reactive and malignant populations, so a marker may reflect cellular composition and not the intrinsic transcriptional properties of the T-cell clones. Single-cell RNA sequencing paired with TCR capture links clonal identity directly to transcriptional state within individual cells.^4,21,22^ In AD, single-cell TCR and transcriptomic profiling has revealed clonal expansion of type-2 and type-22 T cells in lesional skin.^23–26^ These *IL13*-, *IL22*- and *IL26*-expressing clones reside within a specialized immune-stromal niche,^27^ and a similar Th22-dominant endotype has been described in MF-like AD.^28^

Whether individual, clonally expanded CD4⁺ T-cell clones in AD transcriptionally resemble malignant CTCL clones, and might therefore give rise to CTCL, remains unknown. Here, we integrated paired single-cell transcriptome and TCR datasets across CTCL, AD, psoriasis, chronic inflammatory erythroderma and healthy skin to compare dominant clones with library-matched non-expanded T cells. Expanded AD clones acquired a quasi-MF-like phenotype (*CD7*-low, *CD27*-low, type-2/type-22 effector) but lacked malignant and pre-malignant hallmarks, including the CTCL transcriptional program, hypertranscription, aneuploidy and TCR repertoire similarity to CTCL.

## Methods

### Datasets and cohort

Four public series with paired 5′ gene expression and αβ TCR capture were combined: GSE269981 (eCTCL, CIE, AD and healthy skin, with matched blood for eCTCL and CIE),^29^ GSE263881 (MF and SS, CD45-enriched skin and blood),^30^ GSE182861 (CD3⁺ lymphocytes from MF skin and SS blood)^21^ and GSE283500 (sorted T-cell subsets from psoriatic skin).^31^ The healthy-skin libraries of GSE283500 were not used. Donors appearing in more than one series from the same laboratory were deduplicated. Samples MF19 (skin) and SZ22 (blood) of GSE182861 carry an identical malignant receptor on different barcodes and were counted as one patient. The analyzed set comprises 40 patients and 60 libraries (Table 1). Because healthy skin yields too few T cells for clone-level comparison, psoriasis was used as the inflammatory comparator, as it shows comparable clonal expansion in lesional skin. This study used only publicly available, de-identified data; ethics approval and written informed consent were obtained by the original studies [TO CONFIRM wording and whether local institutional review was required].

**Table 1.** Composition of the integrated cohort. MF19 (skin) and SZ22 (blood) of GSE182861 carry an identical malignant receptor and are counted as one patient, so the patient column sums to 41 and the cohort totals 40. The largest clone per library is expressed as a percentage of cells with a paired receptor and was computed in libraries holding paired receptors (HC 4, AD 5, PSO 9, CIE 10, MF 7, SS 8, eCTCL 15). AD, atopic dermatitis; CIE, chronic inflammatory erythroderma; CTCL, cutaneous T-cell lymphoma; eCTCL, erythrodermic CTCL; HC, healthy control skin; MF, mycosis fungoides; PSO, psoriasis; SS, Sézary syndrome.

| Condition | Patients | Skin libraries | Blood libraries | T cells | Cells with paired αβ receptor | Largest clone per library, % (median, range) | Source |
|---|---|---|---|---|---|---|---|
| Healthy skin (HC) | 4 | 4 | 0 | 1,912 | 1,166 | 4.5 (1.7-10.1) | GSE269981 |
| Atopic dermatitis (AD) | 5 | 5 | 0 | 6,502 | 3,856 | 6.8 (1.7-7.0) | GSE269981 |
| Psoriasis (PSO) | 5 | 9 | 0 | 40,544 | 21,712 | 2.3 (1.7-2.9) | GSE283500 |
| Chronic inflammatory erythroderma (CIE) | 5 | 5 | 5 | 57,846 | 37,453 | 3.6 (1.4-17.1) | GSE269981 |
| Mycosis fungoides (MF) | 7 | 9 | 0 | 21,629 | 9,568 | 31.9 (1.1-95.0) | GSE182861, GSE263881 |
| Sézary syndrome (SS) | 7 | 3 | 5 | 35,167 | 22,557 | 55.2 (4.9-97.5) | GSE182861, GSE263881 |
| Erythrodermic CTCL (eCTCL) | 8 | 7 | 8 | 70,579 | 45,506 | 76.1 (3.4-100.0) | GSE269981 |
| Total | 40 | 42 | 18 | 234,179 | 141,818 | - | - |

### Preprocessing and quality control

Cell Ranger filtered matrices were used where deposited. For GSE182861, cells were called from unfiltered droplet matrices with EmptyDrops (ambient profile from droplets of at most 100 UMI, FDR 0.001).^32^ Ambient RNA was removed per library with SoupX^33^ for GSE182861, the only series with unfiltered droplet matrices, and with decontX^34^ for the 52 libraries of the other three series. These corrected counts were used in all differential-expression and signature analyses. Doublets were called in every library with scDblFinder.^35^ Cells were filtered on a two-sided five-median-absolute-deviation (MAD) window for log1p total counts and log1p detected genes, an upper five-MAD bound for the fraction of counts in the top 20 genes, and an upper three-MAD bound for mitochondrial fraction. Fixed floors of 500 UMI and 200 genes and a mitochondrial ceiling of 20% were also applied. Genes detected in fewer than three cells were removed. Quality-control parameters were frozen before analysis and are given in the accompanying configuration file.

### Integration and T-cell annotation

Counts were normalized and log-transformed in Scanpy.^36^ The 5′ skin and blood libraries were integrated with scVI using the library as the batch covariate.^37,38^ The psoriasis libraries, which come from a separate study, were mapped onto the resulting reference with scArches;^39^ median k-nearest-neighbor label confidence was 0.6 to 0.8 per library. Neighborhood graphs, Leiden clustering^40^ and UMAP embedding^41^ were computed in the scVI latent space, and the 21 clusters were annotated by canonical marker expression. All clone-level analyses were restricted to CD4⁺ αβ T cells with a productive paired receptor unless stated otherwise.

### Receptor processing and definition of expansion

Receptor contigs were processed with scirpy.^42^ Barcodes were canonicalized to the 16-nucleotide 10x sequence before joining to gene expression, and receptor barcodes without a quality-control-passing transcriptome were discarded. A clonotype was defined as cells sharing identical *TRA* and *TRB* CDR3 nucleotide sequences within one patient. Clone size was counted separately in each library, and a clone was called expanded at three or more cells within a library. The reference population for every within-library comparison comprised the cells of that library in clonotypes of one or two cells. A frequency-based definition, three or more cells and more than 0.5% of the library’s paired cells, was run as a sensitivity analysis.

### Malignant clone definition

In CTCL libraries, the largest clonotype was designated malignant if it comprised at least 10% of the library’s paired CD4⁺ T cells. The malignant *TRB* lineage included all cells sharing that clonotype’s *TRB* V gene, J gene and a CDR3 sequence within one amino acid substitution, regardless of *TRA*. All other expanded clones in CTCL libraries were labeled reactive.

### Differential expression and pathway activity

Counts were aggregated per library and population, retaining pseudobulks with at least 20 cells, and modeled in PyDESeq2^43,44^ with the design formula ∼ library + state. Because every contrast is performed within a library, study-, chemistry- and patient-level effects are removed. We fitted a joint model across all conditions (107 pseudobulks) and a benign-only model restricted to AD, psoriasis and CIE (42 pseudobulks), because malignant heterogeneity inflates dispersion estimates and reduces statistical power for benign comparisons. Pathway and transcription factor activities were inferred with the univariate linear model of decoupleR applied to the Wald statistics.^45^ Gene sets were MSigDB Hallmark,^46^ Reactome,^47^ Gene Ontology Biological Process and WikiPathways, retrieved through Enrichr,^48^ together with PROGENy^49^ and CollecTRI.^50^ Senescence, chromatin and stress modules were scored against length- and expression-matched control gene sets, with the senescence panel incorporating SenMayo.^51^ Multiple testing was controlled with the Benjamini-Hochberg procedure.^52^

### CTCL marker score and signature scoring

The composite CTCL marker score was defined as the mean log-normalized expression of *KIR3DL2*, *TOX*, *TWIST1*, *DNM3*, *PLS3* and *CD70* minus the mean log-normalized expression of *CD7* and *DPP4*, so that upregulation of the first six genes and loss of the last two both increase the score. This eight-gene composite was assembled for the present study from reported diagnostic markers for MF and SS^17–20,53^ and from the characteristic loss of CD7 and CD26/DPP4 in malignant and clonal T cells.^15,54^ Score shifts between expanded and non-expanded cells were estimated per library by linear regression adjusted for an activation score covariate. Additional gene-signature scores were computed with UCell^55^ and centered on the median of each library’s singleton clones to control for sequencing depth and chemistry.

Libraries with fewer than 20 singletons were centered on the pooled singleton median of their study. One CD8⁺ T cell-sorted psoriasis library (PSO1_CD8), which contained few CD4⁺ T cells, was excluded from the centered scores. Cell-cycle phase was assigned with the Tirosh gene sets,^56^ and cycling cells were additionally defined by detectable *MKI67* or *TOP2A* expression.

### Consensus malignant signature and detection limits

The consensus malignant signature was defined in this study, as no published gene set of this kind exists for CTCL. Each malignant clone was compared with the non-expanded cells of its own library. Genes were included if they showed an absolute log₂ fold change ≥1 in at least 75% of malignant libraries, reached an adjusted *P* < 0.05 for at least one malignant state in the joint model and were detected in at least 10% of malignant cells. Genes that changed in the same direction in benign expanded clones, with a median absolute log₂ fold change ≥0.5, were removed. TCR, immunoglobulin, sex-chromosome, mitochondrial and ribosomal genes were excluded. A cell was classified as malignant-like if its score exceeded the higher of two values, the 99th percentile of healthy-skin cells and the 25th percentile of malignant cells. The healthy-skin percentile was the higher value (0.117 versus 0.103) and therefore set the threshold, which fixes the false-positive rate at 1.09% by construction. Sensitivity at AD sequencing depth was evaluated by binomial thinning of each malignant cell to a total UMI count drawn at random from the AD cells, followed by rescoring. One-sided 95% upper bounds on the true malignant fraction per patient were computed as the Clopper-Pearson bound on the observed malignant-like fraction divided by the thinned sensitivity. No false-positive cells were subtracted, which gives the most conservative bound. Detection power was estimated by *in silico* spiking of thinned malignant cells into each patient’s cell population at defined fractions. Generalization was assessed by leave-one-study-out cross-validation, in which the signature was re-derived with one CTCL study omitted, using the same rules without the joint-model significance criterion, and the held-out clones were scored.

### Copy-number inference

Arm-level copy number was inferred per clone with infercnvpy on ambient-corrected counts, with activation and cell-cycle genes removed, following the approach of Patel et al.^57^ Expression was smoothed over windows of 250 genes with a step of 10 genes. Each clone was scored against 300 random draws of singleton cells matched for cycling and activation tertile, and these cells were held out from the copy-number reference. For malignant clones, the singletons came from the benign-condition libraries of the same study, or from all libraries of that study when fewer than 400 such cells were available. For benign expanded clones, they came from the same library, with malignant lineage cells excluded, or from the study-level pool when the library held fewer than 100. A clone was called copy-number-positive when its genome-wide burden had a *z*-score of at least 4 and at least one chromosome arm had an absolute *z*-score of at least 4.

Detection power was estimated by subsampling malignant clones to defined cell numbers against the matched null.

### Regulon, trajectory and velocity analysis

Regulons were inferred with pySCENIC over three GRNBoost2 seeds, retaining 126 consensus regulons. Activity was summarized per patient as the AUCell difference between a state and that patient’s reference cells.^58,59^ Developmental potential was estimated with CytoTRACE 2^60,61^ on native counts and on counts downsampled to 2,000 UMI. Pseudotime and partitions were computed with Monocle 3^62,63^ in the scVI latent space, separately for each patient, with the root placed in that patient’s own most naive-like non-clonal cells. These were the 5% of cells with the highest score for *CCR7*, *SELL*, *TCF7* and *LEF1* minus *CD69*, *ITGAE* and *HLA-DRA*. A run on all patients combined was rooted in naive-like cells of healthy, AD and CIE donors. Batch alignment with align_cds was tested as a sensitivity analysis in an earlier combined run. RNA velocity was computed per patient for libraries from three studies with raw reads (GSE182861, GSE263881 and GSE283500). For GSE263881 and GSE283500, spliced and unspliced counts were generated from the first 11 to 43 million read pairs of each library with the nac workflow of kallisto, bustools and kb-python.^64,65^ For GSE182861, they were generated with velocyto^66^ from the deposited Cell Ranger alignments. Velocity genes were restricted to the same 2,020-gene panel in all libraries. The counts were analyzed with scVelo^67^ and CellRank.^68^ GSE269981 deposits no raw reads, so velocity could not be computed for AD or healthy skin.

### Hypertranscription

Transcriptional output per cell was estimated following Kim et al.^69^ Absolute scaling was measured against the singleton CD4⁺ T cells of the same 10x library (cells of the malignant *TRB* lineage excluded), which share tissue handling, chemistry, run and sequencing depth. The primary measure was total decontX counts per cell, that is, counts after ambient RNA removal. For each library, a linear model of log₂ total counts on clone membership was fitted, adjusted for cycling status, Tirosh S and G2/M scores and a 16-gene activation score (*CD69*, *IL2RA*, *ICOS*, *TNFRSF4*, *TNFRSF9*, *TNFRSF18*, *CD38*, *IRF4*, *CD40LG*, *CRTAM*, *NR4A1*, *NR4A2*, *EGR2*, *MYC*, *CD83* and *TFRC*). A cell was called cycling if *MKI67* or *TOP2A* was detected. Library estimates were averaged within a patient and compared across patients by Wilcoxon signed-rank test, with Mann-Whitney tests between groups and Benjamini-Hochberg correction across all between-group contrasts. Two sensitivity analyses were run: the same model on non-cycling cells only, and a model carrying the decontX contamination fraction as an additional covariate. The second model over-adjusts, because that fraction is ambient counts divided by the cell’s total counts and therefore falls as the cell’s own mRNA rises; it is reported as a conservative bound. Activity of the four hypertranscription programs of Kim et al. was scored on the MSigDB 2024.1 GO:BP sets GOBP_CHROMATIN_REMODELING, GOBP_DNA_REPAIR, GOBP_RIBOSOME_BIOGENESIS and GOBP_TRANSLATION, with cell-cycle, TCR, immunoglobulin and mitochondrial genes removed. Activity was expressed in standard deviations of the library’s reference cells after adjustment for per-cell depth and ambient fraction. Skin and blood were compared within the eCTCL patients with both compartments, as the difference between the malignant clone’s effect and that of the non-malignant expanded clones of the same patient. Deposited raw counts were available for 9 psoriasis libraries; the remaining 49 used the pre-decontX layer (SoupX-corrected where SoupX had been applied). Because GSE182861 libraries lacked a decontX estimate, their primary and contamination-adjusted values were identical.

### Clone-level classification

To test whether a malignant clone can be recognized from expression alone, without copy-number inference, clones of at least five cells were classified by L2-regularized, class-balanced logistic regression on clone-level features. Each panel gene contributed two features per clone: the fraction of its cells in which the gene was detected and the mean expression across its cells, each centered on the singleton cells of the same library. Models were fitted and evaluated by leave-one-patient-out cross-validation across 686 clones, of which 36 were malignant, with every clone of the held-out patient excluded from fitting. Four classifiers were compared: a six-gene panel (*CD27*, *KIR3DL2*, *TOX*, *SATB1*, *CD7* and *DPP4*), an extended 15-gene panel (the same six genes plus *CCR4*, *CCR7*, *SELL*, *PLS3*, *TWIST1*, *GNG4*, *TNFSF11*, *PTHLH* and *KRT7*), *CD7* alone, and a fixed detection rule scoring a clone as malignant when its centered detection fraction was low for *CD7* and high for either *KIR3DL2* or *TOX*. The cutoffs of this rule were chosen in the training patients by the Youden index. The consensus malignant signature score was evaluated in the same scheme for reference. Its apparent performance is optimistic, because the signature was derived on these same malignant clones. Regression coefficients were standardized so that weights could be compared across genes. To establish how small a clone may be and still be classified, every clone was subsampled to 5, 10 and 20 cells over 20 random draws, and the AUROC averaged across draws is reported at each size.

### Receptor distance, specificity annotation and HLA genotyping

Distances between receptors were computed with TCRdist^70^ on CDR3β and on paired chains and annotated against VDJdb.^71^ For each malignant lineage, the nearest clonotype of every other patient was identified by condition, and the resulting percentiles were compared with those of 50 non-expanded clonotypes from the same patient with the same CDR3β length. Class I and class II HLA alleles were genotyped from 5′ reads with T1K,^72^ split by cell barcode into malignant and non-malignant fractions.

### Statistics

Two-group comparisons of per-library or per-patient values used the Mann-Whitney *U* test, paired comparisons the Wilcoxon signed-rank test, and proportion comparisons the binomial test. All tests were two-sided unless otherwise stated. Classifier performance was evaluated by leave-one-patient-out cross-validation on clones of at least five cells, with confidence intervals derived by bootstrap resampling. Random seeds for all analyses are fixed in the deposited code.

## Results

### Expanded AD clones share CD7 loss and a type-2 program with CTCL

To compare clonal T-cell expansion across inflammatory and malignant skin disease, we integrated four public single-cell datasets with paired 5′ transcriptomes and αβ TCR sequences. The resulting atlas comprised 234,179 T cells from 40 patients (60 libraries; 141,818 TCR-paired cells; Figure 1a-c; Table 1). Dominant clone size alone separated malignant from inflammatory samples. The largest clone accounted for a median of 31.9% of paired cells in MF, 55.2% in SS and 76.1% in erythrodermic CTCL (eCTCL), compared with 6.8% in AD, 2.3% in psoriasis and 3.6% in chronic inflammatory erythroderma (CIE) (Figure 1d).

**Figure 1.**
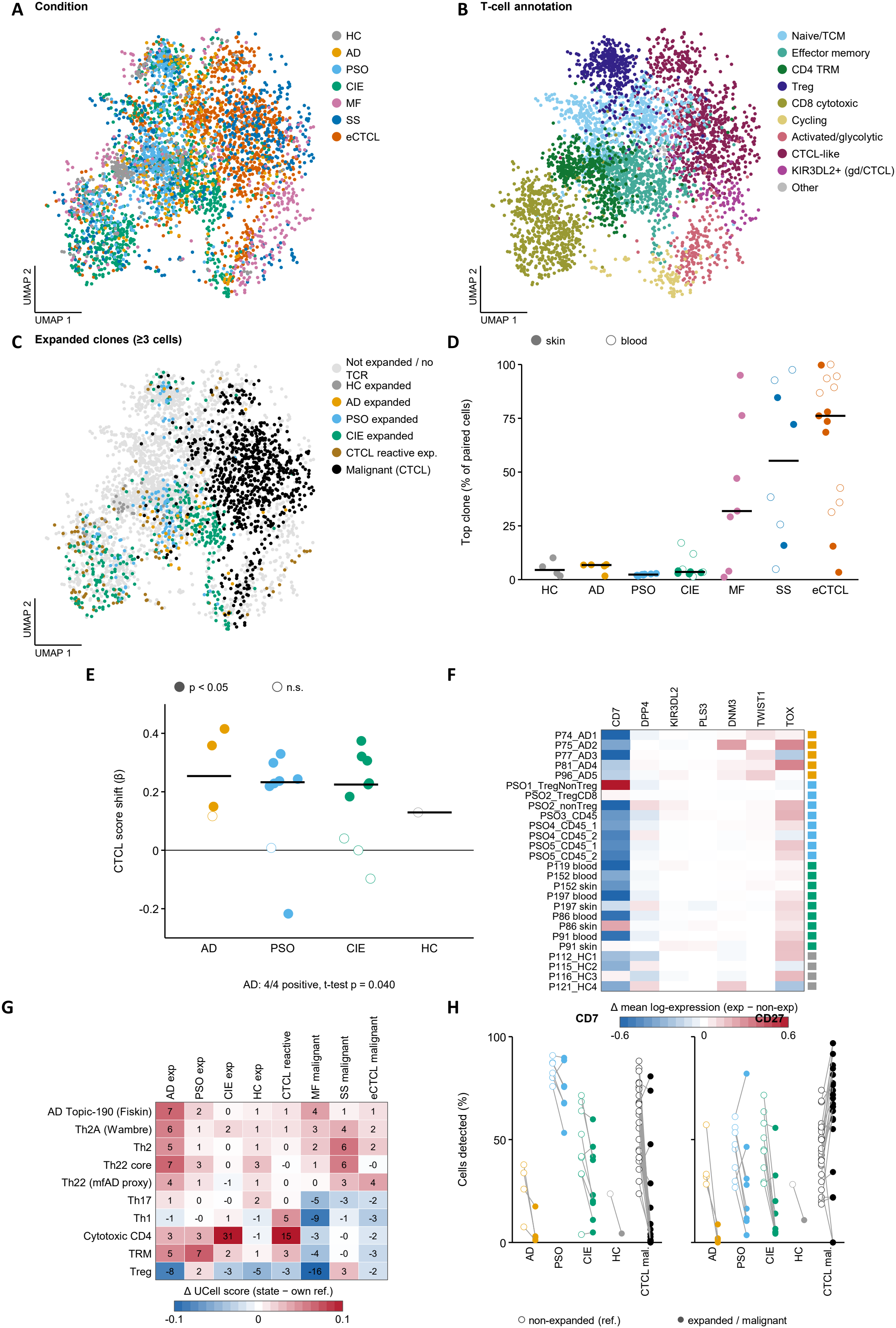
Integrated skin and blood T-cell atlas and CTCL marker score in expanded clones. (a-c) UMAP of 234,179 integrated T cells (scVI, library as batch; psoriasis mapped with scArches), displayed as a stratified random subsample of 4,001 cells and colored by condition (a), marker-based annotation of the 21 Leiden clusters (b) and clonal expansion (c; clone defined as ≥3 cells sharing identical *TRA* and *TRB* CDR3 nucleotide sequences within a library; malignant, dominant CTCL clone plus its *TRB* lineage). (d) Frequency of the largest clone per library (percentage of cells with a paired receptor); filled symbols, skin; open symbols, blood; horizontal bar, median. Cohort composition is detailed in Table 1. (e) Shift in a CTCL marker score (*KIR3DL2*, *TOX*, *TWIST1*, *DNM3*, *PLS3* and *CD70*, minus *CD7* and *DPP4*) in expanded (≥3 cells) versus non-expanded CD4⁺ T cells within the same library, estimated per library by linear regression adjusted for an activation score (decontX counts). Dots represent individual libraries; filled, *P* < 0.05; open, not significant (n.s.); horizontal bar, median. AD: 4/4 libraries positive (median *β* = 0.25; one-sample *t*-test *P* = 0.040); PSO: 7/8 positive (median *β* = 0.23; AD vs. PSO Mann-Whitney *P* = 0.57). (f) Difference in mean log-normalized expression (expanded minus non-expanded) for individual CTCL markers per library (rows colored by condition). The score shift is driven primarily by *CD7* and *DPP4* loss, while *KIR3DL2*, *PLS3* and *TWIST1* remain largely unchanged. (g) Program scores (UCell) of expanded and malignant CD4⁺ T cells relative to autologous reference cells (median across patients; values ×100). AD expanded clones (*n* = 4 patients) show the strongest gains in AD Topic-190, Th2A, Th2 and Th22 programs (4/4 patients each); PSO clones upregulate a tissue-resident memory (TRM) program; and CIE clones upregulate cytotoxic CD4 and Th1 programs. Malignant cells show modest Th2/Th22-core gains together with loss of Th1, Th17, TRM and Treg programs. (h) Detection rates (% of cells) for *CD7* and *CD27* in non-expanded (open) and expanded or malignant (filled) cells within the same library (libraries with ≥20 cells per group; lines connect paired populations). AD, atopic dermatitis; CIE, chronic inflammatory erythroderma; eCTCL, erythrodermic CTCL; HC, healthy skin; MF, mycosis fungoides; PSO, psoriasis; SS, Sézary syndrome.

We next asked whether expanded inflammatory clones express established CTCL diagnostic markers, combined into a composite score in which gain of *KIR3DL2*, *TOX*, *TWIST1*, *DNM3*, *PLS3* and *CD70* and loss of *CD7* and *DPP4* both raise the value.^15,17–20,53,54^ To control for T-cell activation, the score was regressed on clone status (expanded or non-expanded) within each library, with a per-cell activation score as a covariate, on decontX-corrected counts. The composite CTCL marker score increased in expanded compared with non-expanded clones in all four AD libraries (median β = 0.25, *P* = 0.040) and in seven of eight psoriasis libraries (median β = 0.23; Figure 1e). Decomposition of the score showed that this shift arose almost entirely from loss of *CD7* and *DPP4*, which was shared by all benign conditions including healthy skin. *KIR3DL2*, *PLS3* and *TWIST1* expression did not change (Figure 1f). In pseudobulk differential expression, *CD7* loss was deeper in expanded AD clones than in psoriasis (*P*adj = 0.0031; Supplementary Figure S1). *CD7* was detected in 2.7% of expanded AD cells and in 29.9% of non-expanded reference cells. Fourteen induced genes overlapped between expanded AD and CTCL clones (*P* = 6 × 10⁻⁴). Seven of these genes (*KRT7*, *IQCG*, *TSPAN2*, *LMO4*, *ANKRD28*, *PRDX1* and *NME2*) were not induced in psoriasis or healthy-skin expansion (Supplementary Figure S2).

We then asked which effector programs characterized expanded clones in each condition. In all four patients, expanded AD clones upregulated the AD Topic-190,^27^ Th2A and Th22 core programs and expressed *IL13* in 41.2% of cells without detectable *IL13RA1* (Figure 1g, Supplementary Figure S3). Psoriasis clones acquired a tissue-resident memory (TRM) program, and CIE clones gained Th1 and cytotoxic signatures (Figure 1g). Malignant CTCL clones showed modest Th2/Th22 enrichment together with *GATA3*, *HPGDS*, *CCR4* and *IL9R* expression and loss of *IL2RA* and *IL7R* (Figure 1g, Supplementary Figure S4), but diverged from AD clones in the expression of *CD27*. In AD, *CD27* decreased by 5.19 log₂ fold-change units, compared with 1.22 units in psoriasis (interaction *P*adj = 0.0101). The fraction of *CD27*-positive cells fell from 32.6% in non-expanded to 1.6% in expanded AD cells. Malignant clones retained or increased *CD27* (median +0.14 log₂ fold-change units; detection from 44.4% to 67.3%; Figure 1h). Thus, benign clonal expansion resembles CTCL mainly through *CD7* downregulation, whereas expanded AD clones differentiate into *CD7*-low, *CD27*-low type-2/type-22 effectors.

### A conserved malignant proliferative program is absent from AD clones

To test whether expanded AD clones occupy a pre-malignant state,^73–75^ we first defined a malignant program conserved across CTCL entities. Malignant skin clones in MF, SS and eCTCL shared upregulation of MYC targets, E2F targets, the G2/M checkpoint, oxidative phosphorylation and mTORC1 signaling. These changes were accompanied by repression of the interferon-α/γ, TNF-NF-κB, IL-6/JAK/STAT3 and IL-2/STAT5 pathways (Figure 2a).

**Figure 2.**
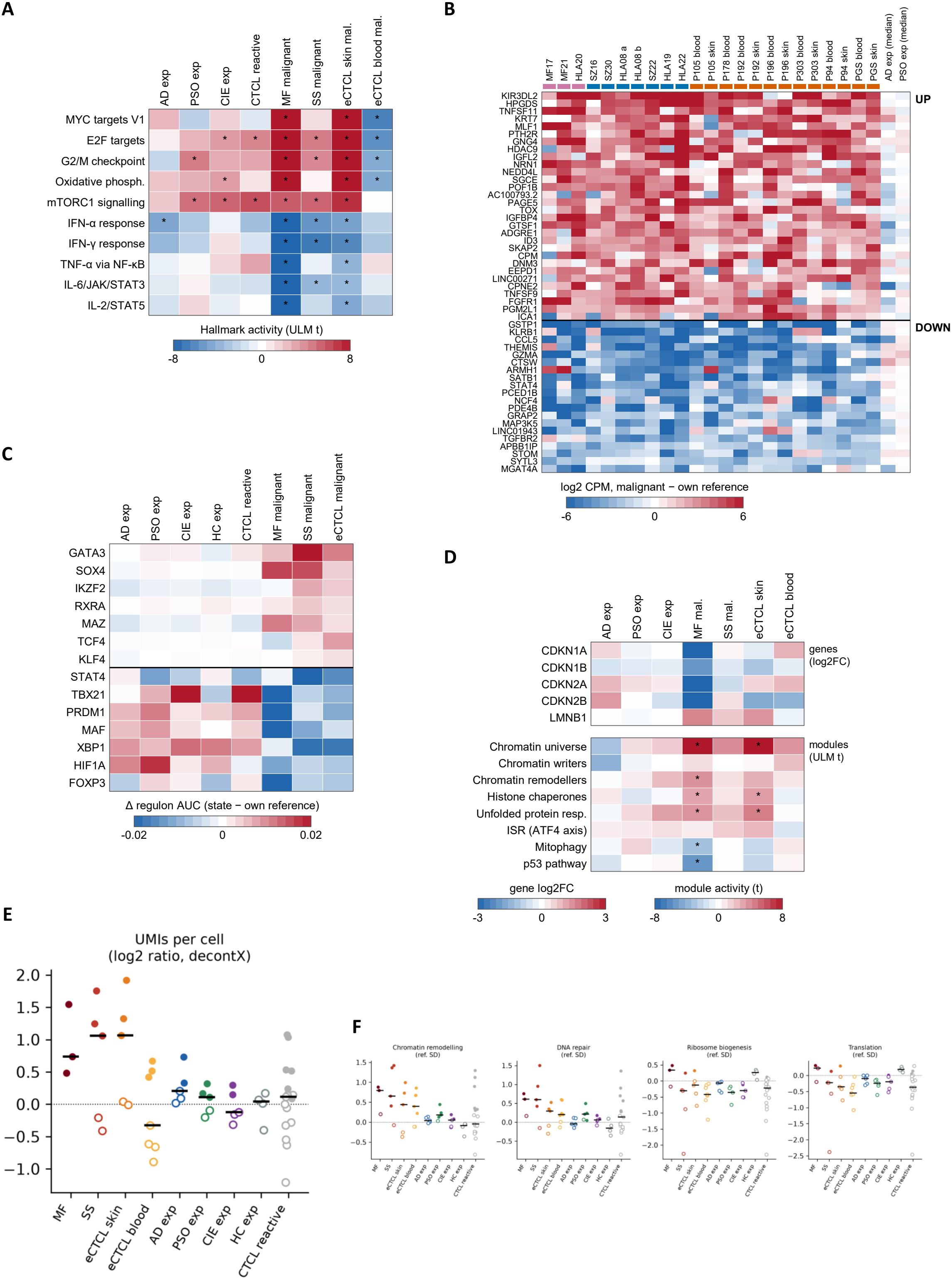
A shared malignant program across MF, SS and erythrodermic CTCL. (a) Hallmark pathway activity. Asterisk, *q* < 0.05. States: AD exp (*n* = 4 libraries), PSO exp (*n* = 8), CIE exp (*n* = 9), CTCL reactive (*n* = 19), MF (*n* = 3), SS (*n* = 6), eCTCL skin (*n* = 4) and eCTCL blood (*n* = 7). The AD expansion signature correlates with PSO (*ρ* = 0.28) and CIE (*ρ* = 0.30) expansion, and only weakly with malignant states (*ρ* = 0.02-0.17). (b) Consensus malignant signature (43 upregulated and 26 downregulated genes: |log₂FC| ≥ 1 in ≥75% of malignant libraries, detected in ≥10% of cells, and median benign-expansion |log₂FC| < 0.5). Shown are the top 30 upregulated and 20 downregulated genes as log₂CPM of each malignant library minus its own reference cells, with median AD and PSO expanded clones for comparison. The top color bar indicates entity (MF, SS, eCTCL). (c) pySCENIC regulon activity (3 GRNBoost2 seeds, 126 consensus regulons), displayed as median per-patient ΔAUCell relative to autologous reference cells. (d) Cell-cycle inhibitors and *LMNB1* (pseudobulk log₂FC, same model as a) together with chromatin, proteostasis and stress modules (decoupleR activity on the same statistics; asterisk, *q* < 0.05). (e) Hypertranscription quantified as total UMIs per cell relative to singleton CD4⁺ T cells within the same 10x library (per-library linear model on log₂ decontX counts, adjusted for cycling, S and G2/M scores and an activation score). Dots represent individual patients (filled where significant within the library); horizontal bar, median. (f) Activity of the four hypertranscription programs^69^ (GO chromatin remodeling, DNA repair, ribosome biogenesis and translation) in reference-SD units, additionally adjusted for per-cell sequencing depth and ambient RNA fraction.

Circulating eCTCL clones showed the reverse pattern for the proliferative arm, consistent with quiescence in blood.^22,76^ Expanded clones in AD, psoriasis and CIE showed neither the proliferative nor the repressive arm. The AD expansion profile correlated with the profiles of benign inflammatory states (ρ = 0.28-0.30) and only weakly with those of CTCL (ρ = 0.02-0.17). We next derived a 69-gene consensus malignant signature (43 upregulated and 26 downregulated genes). Each malignant clone was compared with non-expanded T cells of its own library, and genes were retained when they were differentially expressed consistently across malignant libraries and unchanged in benign clones (thresholds in Materials and Methods and the Figure 2b legend). The signature included *KIR3DL2*, *TOX*, *DNM3*, the cancer-testis antigens *PAGE5* and *GTSF1*, and *TNFSF11* and *PTH2R*. It also captured loss of *SATB1*, *STAT4*, *FAS* and the cytotoxic effectors *GZMA*, *CCL5* and *CTSW* (Figure 2b). Regulon inference showed activation of *GATA3* (17/17 patients) and *SOX4* (16/17) and loss of *STAT4*, *TBX21*, *PRDM1* and *MAF* activity in CTCL. None of these regulon changes was detected in AD (Figure 2c). *FOXP3* gain has been reported during Sézary progression.^22^ In our data, *FOXP3* expression and regulon activity decreased relative to library-matched reference T cells in both CTCL (median −7.85 log₂ fold-change units) and AD (−4.18 units; Supplementary Figure S1, Figure 2c), consistent with lower regulatory T-cell representation within expanded clones. Malignant skin clones also repressed *CDKN1A*, *CDKN1B*, *CDKN2A* and *CDKN2B* and induced *LMNB1*, a pattern consistent with senescence bypass. They further induced chromatin-remodeling machinery (*t* = 9.24, *q* < 0.001) and the unfolded protein response. AD clones showed a non-significant trend in the opposite direction for chromatin writers (*t* = −4.07, *q* = 0.083; Figure 2d).

To test whether pseudobulk analysis masked a rare pre-malignant subpopulation, we scored individual CD4⁺ T cells against the consensus signature. The cutoff was set at the higher of the healthy-skin 99th percentile and the malignant 25th percentile (score 0.116). This cutoff was exceeded by 65.4% of malignant clone cells, compared with 0.09% of AD cells (3/3,378), 0.21% of psoriasis cells and 0.18% of CIE cells (Supplementary Figure S5). All three benign fractions lay below the 1.09% healthy-skin false-positive rate, and the passing benign cells lacked *KIR3DL2*, *DNM3*, *PTH2R* and *TNFSF11* expression. Because AD libraries were sequenced less deeply, sensitivity was re-estimated after binomial thinning of malignant cells to AD depth (0.166, compared with 0.654 at native depth; Supplementary Figure S5). The one-sided 95% upper bound on a true malignant-like fraction was 1.38% across pooled AD cells (1.61-9.84% per patient). Leave-one-cohort-out validation supported clone-level discrimination by the signature (AUROC 0.999-1.000; Supplementary Figure S5).

We next asked whether malignant clones show hypertranscription, a global rise in transcriptional output linked to regeneration and carcinogenesis.^69,77,78^ Malignant skin clones carried a median of 2.09-fold more UMIs per cell than matched reference cells (*P* = 0.006), and the excess persisted in non-cycling cells (2.05-fold; Figure 2e, Supplementary Figure S6). Of the four hypertranscription programs,^69^ chromatin remodeling and DNA repair activity were elevated in malignant clones (+0.65 and +0.42 reference SD), whereas ribosome biogenesis and translation were unchanged (Figure 2f). Expanded AD clones showed a 1.15-fold ratio of total UMIs per cell relative to singleton cells of the same library, which was not statistically distinguishable from no change in the within-library test. Expanded clones in psoriasis, CIE and healthy skin showed no excess over their reference cells, and chromatin-remodeling and DNA-repair activity remained at reference levels in all benign groups. With five patients per inflammatory arm, no between-group difference remained significant after false discovery rate correction (lowest *q* = 0.31), so each group was compared only with its own reference. In the five patients with paired skin and blood, malignant and non-malignant expanded clones both had higher UMI counts in skin than in blood, by a similar margin (difference-in-differences *P* = 0.78; Supplementary Figure S6). This skin-blood difference is therefore attributable to the compartment reference and is shared by malignant and non-malignant clones. In summary, hypertranscription with increased chromatin-remodeling and DNA-repair activity is a proliferation-independent feature of malignant CTCL skin clones and was not detected in expanded AD clones.

### Aneuploidy and isolated trajectories separate malignant from benign clones

We next asked whether malignant and benign clones differ in inferred genomic instability. Arm-level copy-number inference detected aneuploidy in all 25 malignant clones (median burden *z* = 18.4). Aneuploidy was detected in 0/57 AD, 6/515 psoriasis, 3/495 CIE and 10/407 reactive CTCL clones (Figure 3a, Supplementary Figure S7). Of the 18 copy-number-positive benign or reactive clones, 11 belonged to the malignant *TRB* lineage, and median burden in the benign groups ranged from *z* = −0.05 to 0.66. Malignant clones carried canonical CTCL alterations, including gains of 17q (72%) and chromosome 7 (64%) and losses of chromosomes 10 (64%), 13q (60%), 9p (52%) and 6q (44%).^79–81^ In the single patient with typeable raw reads, focal loss of an HLA class I haplotype (*B*07:02-C*07:02*) was also detected (Supplementary Figure S8).^30^ Subsampling showed 89% detection power at 10 cells and 21% at 3 cells, whereas the median AD clone comprised 4 cells (Supplementary Figure S9). Large-scale aneuploidy was not detected in any evaluable AD clone, although detection power at the median AD clone size was limited.

**Figure 3.**
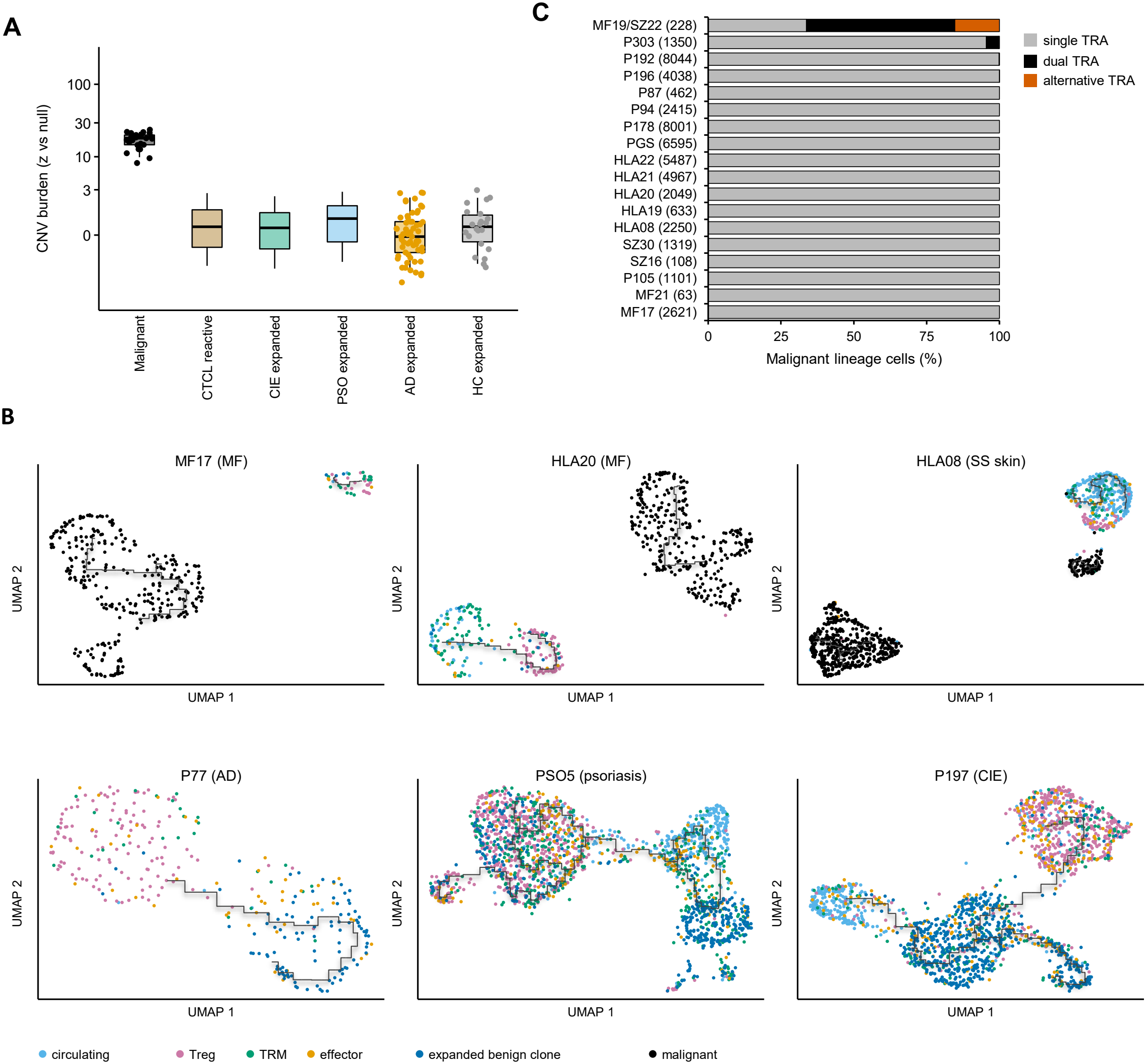
Malignant clones are aneuploid, trajectory-disconnected and clonally independent of inflammatory repertoires. (a) Genome-wide copy-number burden per clone (infercnvpy on decontX counts with activation and cell-cycle genes removed; all clone sizes; *z*-score against a null of non-expanded cells matched for cycling and activation tertile; signed log scale). Boxes represent the interquartile range and whiskers the 5th-95th percentiles. Copy-number-positive clones: malignant, 25/25; CIE, 3/495; PSO, 6/515; AD, 0/57; HC, 0/22; CTCL-reactive, 10/407. (b) Monocle 3 partitions and pseudotime in the scVI latent space, computed per patient and rooted in each patient’s own naive-like non-clonal cells. Malignant clones occupy an isolated partition in 9/15 patients (versus 3/26 benign expanded clones), with graph connectivity to surrounding T cells reduced to 0.17 of the matched benign baseline (*P* = 2 × 10⁻⁵). AD clones connect to inflammatory effector populations, whereas PSO and CIE clones connect to tissue-resident memory (TRM) populations. (c) *TRA* configuration of cells carrying the malignant *TRB* (exact or 1-amino-acid variants) per patient (cell counts in parentheses; MF19/SZ22 combined). The malignant lineage is *TRA*-monoclonal in most patients and dual-*TRA* in MF19/SZ22 and P303; an alternative *TRA* uncoupled from the primary *TRA* is confined to a small subset of low-UMI cells.

We then used Monocle 3 to ask whether malignant clones lie on the differentiation continuum of the surrounding T cells. Malignant clones occupied disconnected partitions in 9 of 15 patients, compared with 3 of 26 benign expanded clones. Graph connectivity of malignant clones was reduced to 0.17 of the benign baseline (*P* = 2 × 10⁻⁵; Figure 3b, Supplementary Figure S1).

Expanded AD clones remained integrated within inflammatory effector trajectories, whereas psoriasis and CIE clones mapped to TRM states. CytoTRACE 2 placed all expanded clones within a differentiated range (medians 0.06-0.11). We found no evidence of directional inflow from non-clonal T cells into malignant clones by RNA velocity (*P* = 0.56; Supplementary Figure S11), which could not be computed for AD because raw reads were not deposited.

We next examined whether malignant and AD clones are related at the receptor level. In CTCL patients, 98.3-100% of signature-positive cells belonged to a single *TRB* lineage, which was *TRA*-monoclonal in 14 of 17 evaluable patients and dual-*TRA* in two (Figure 3c). Only one convergent malignant receptor pair was observed between unrelated patients (P105 and HLA22; paired TCRdist = 9; Supplementary Figure S12).^82^ No expanded AD clonotype fell within TCRdist 24 of a malignant receptor (minimum distance 27). Malignant receptors were no closer to AD clonotypes than to non-expanded controls (mean percentile 0.44, *P* = 0.38; Supplementary Figure S13). A query of VDJdb returned no exact matches for malignant clonotypes and only five low-confidence cytomegalovirus near-matches within TCRdist 12. Expanded benign and CTCL-reactive clonotypes matched known entries more frequently than matched non-expanded controls (*P* = 0.036; Supplementary Figure S14). Together, the copy-number, Monocle 3 trajectory and TCR repertoire analyses indicate that malignant CTCL clones are developmentally disconnected from the surrounding inflammatory T cells, whereas expanded benign clones remain integrated within the inflammatory compartment.

### A six-gene clone classifier separates CTCL from inflammatory diseases

Finally, we asked whether clone-level expression alone, without copy-number inference, suffices to identify malignant clones. In leave-one-patient-out cross-validation across 686 clones of at least five cells (36 malignant), a six-gene logistic model comprising *CD27*, *KIR3DL2*, *TOX*, *SATB1*, *CD7* and *DPP4* achieved an AUROC of 0.978 (95% CI 0.946-0.997). At 95% specificity the model had 88.9% sensitivity (Figure 4a). An extended 15-gene panel reached an AUROC of 0.996 (Materials and Methods), and *CD7* alone reached 0.772 (Figure 4a). Retained *CD27* contributed the largest standardized weight, followed by elevated *KIR3DL2* and *TOX* and reduced *SATB1* (Figure 4b). Performance was maintained when clones were downsampled to five cells (AUROC 0.963; Figure 4c). In eight CTCL patients with matched skin and blood, every malignant skin clone was the top-ranked clone in blood (median 51% of TCR⁺ blood cells, compared with ≤1% for reactive or erythrodermic skin clones). In skin, malignant cells retained higher tissue-residency (*P* = 0.023) and lower recirculation (*P* = 0.008) scores than in blood (Figure 4d-e). Thus, a six-gene expression panel identified malignant clones of five or more cells without copy-number inference.

**Figure 4.**
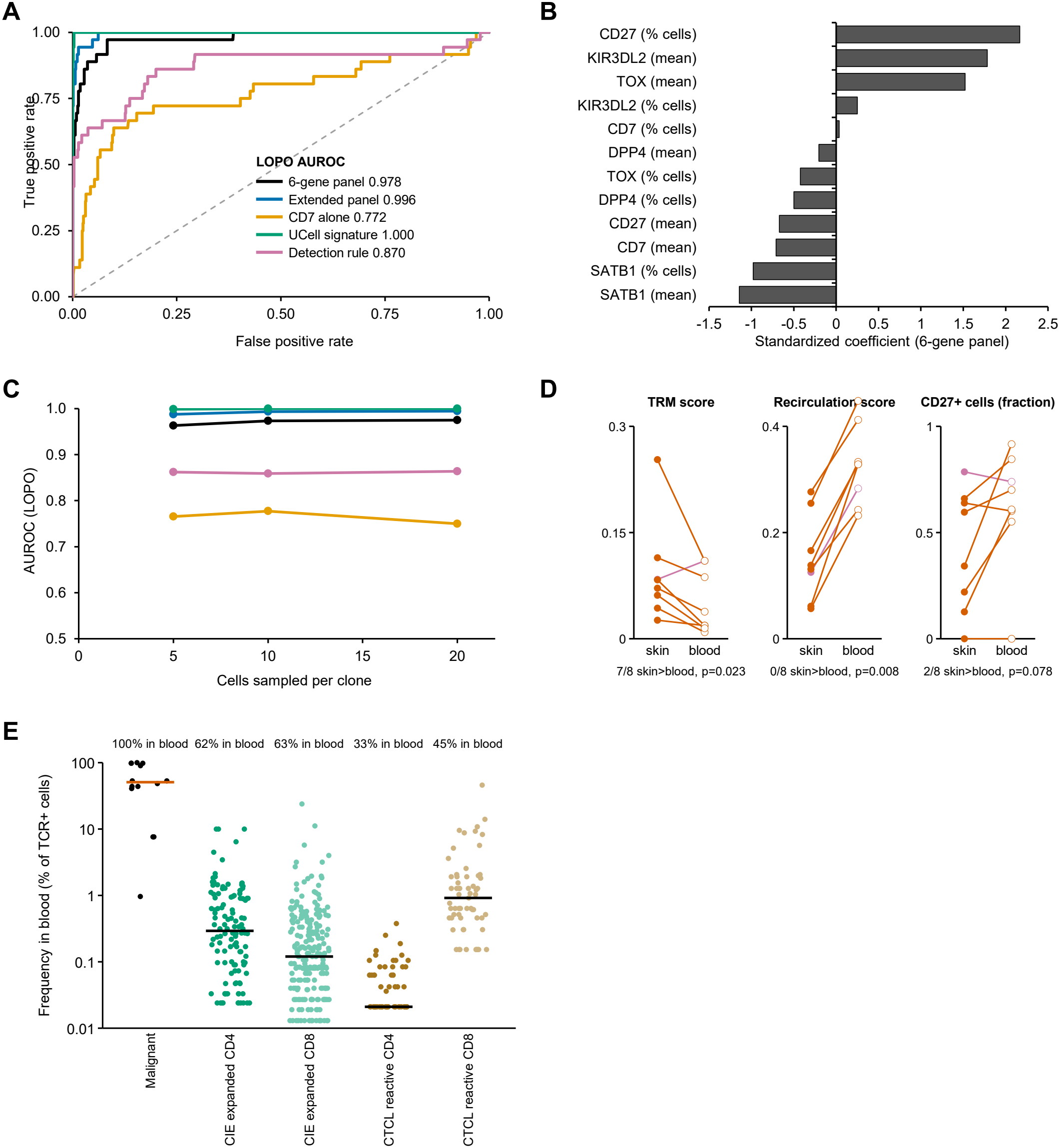
A clone-level classifier and the skin-blood compartment of malignant clones. (a) Leave-one-patient-out (LOPO) ROC curves for classifying clones of ≥5 cells (686 clones, 36 malignant, 18 patients) as malignant. Logistic regression models were built on clone-level detection fraction and library-centered mean expression of a six-gene panel (*CD7*, *CD27*, *DPP4*, *KIR3DL2*, *TOX* and *SATB1*), an extended 15-gene panel, *CD7* alone, the UCell signature score (optimistic; derived on the same malignant clones) and a fixed detection rule (low *CD7* detection with high *KIR3DL2* or *TOX* detection). (b) Standardized coefficients of the six-gene panel. Retained *CD27* detection together with high *KIR3DL2* and *TOX* expression and low *SATB1* drives classification, whereas *CD7* adds little beyond the remaining markers. (c) AUROC when each clone is subsampled to *n* cells (mean of repeated draws). Performance is maintained down to 5 cells per clone; most AD clones (median 4 cells) fall below this threshold. (d) Paired comparison of malignant cells from the same clone in skin versus blood (*n* = 8 patients with both compartments; lines connect paired samples; filled, skin; open, blood). Malignant skin cells show higher tissue-residency (TRM) and lower recirculation scores than their circulating counterparts (Wilcoxon *P* = 0.023 and *P* = 0.008, respectively). (e) Blood frequency of skin clones whose *TRB* CDR3 is also detected in the autologous blood compartment (% of TCR⁺ cells). Blood samples for AD, HC and PSO were unavailable.

## Discussion

The hypothesis that clonally expanded T cells in AD represent a pre-malignant continuum toward CTCL is clinically attractive, given the shared type-2 inflammatory profile and the occasional emergence of CTCL in patients with AD under immunosuppression.^7,10^ Our single-cell clonal analysis does not support this model. Expanded CD4⁺ T-cell clones in AD lacked the core molecular hallmarks of malignant CTCL clones and had the features of differentiated *CD7*-low, *CD27*-low type-2/type-22 effectors.

In our data, the resemblance between MF and inflammatory dermatoses at the marker and transcriptional levels arose largely from *CD7* downregulation shared by expanded CD4⁺ clones in all conditions.^20,54,83^ Previous single-cell studies compared MF-like AD^28^ or parapsoriasis^84^ directly with MF, a design in which shared signals cannot be separated from those of clonal expansion in general. With psoriasis as a non-type-2 comparator, 7 of the 14 genes co-induced in AD and CTCL (*P* = 6 × 10⁻⁴) were also upregulated in psoriasis or healthy-skin expansion. Only seven genes (*KRT7*, *LMO4*, *TSPAN2*, *IQCG*, *PRDX1*, *NME2* and *ANKRD28*) were specifically shared by AD and CTCL.

The malignant CTCL program was conserved across MF, SS and eCTCL. It comprised *GATA3*- and *SOX4*-associated proliferation, senescence bypass (*CDKN1A*, *CDKN2A* and *CDKN2B* repression with *LMNB1* induction), unfolded protein response activation and proliferation-independent hypertranscription.^4,69,85^ Malignant clones also showed elevated chromatin-remodeling and DNA-repair scores, which were not detected in expanded clones in AD, psoriasis or CIE. We found no evidence of developmental continuity between malignant and benign clones in Monocle 3 trajectories, of TCR resemblance, or of large-scale copy-number alterations shared with benign clones.

Our CTCL cohort comprises Sézary syndrome, erythrodermic CTCL, and advanced or leukemic mycosis fungoides, whereas diagnostic overlap with atopic dermatitis occurs almost exclusively in patch and early plaque mycosis fungoides. Whether the malignant program described here is already present at that stage remains untested, so the separation we report may overestimate what is seen in early disease. In addition, the cohorts are small and were generated across different laboratories using different chemistries and cell-enrichment protocols, limiting the conclusions that can be drawn from between-condition comparisons. Our data cannot exclude two further possibilities. First, a rare malignant clone could lie below our detection limit or be missed by biopsy sampling. At AD sequencing depth, sensitivity for a known malignant cell fell to 17%, which yields a one-sided 95% upper bound of 1.4% for pooled AD cells (9.8% in the least informative patient) and 22% power for a 10-cell clone. Substantial intra- and inter-lesional heterogeneity in MF compounds this limitation.^86,87^ Second, expanded AD clones could harbor founding driver mutations selected by chronic inflammation^88,89^ without having adopted a malignant transcriptome. Analogous states include clonal hematopoiesis with *DNMT3A*, *TET2* or *ASXL1* mutations,^90,91^ *TET2*-associated progenitor lesions in angioimmunoblastic T-cell lymphoma^92^ and low-allele-fraction *STAT3* mutations in CD8⁺ T cells in rheumatoid arthritis.^93^ This possibility is biologically plausible because lymphoma risk is elevated in chronic inflammatory diseases, including AD,^94–96^ severe psoriasis,^97^ hidradenitis suppurativa^98,99^ and rheumatoid arthritis.^100^ Single-cell transcriptomics alone cannot exclude such a mutation-defined state. The transcriptional correlate reported for *DNMT3A*- or *TET2*-mutant clones is inflammatory priming, such as elevated *IL1B*, *IL6R* and *NLRP3* expression in monocytes.^101^ The chromatin-remodeling and transcriptional-output signatures measured here do not capture this state, and we did not observe it in expanded AD clones. Resolving whether founding driver mutations reside within expanded AD skin clones will require error-corrected deep sequencing or single-molecule sequencing^102^ of sorted clones, with the capacity to detect variants present in fewer than 1 in 10,000 cells.^103,104^

A secondary result of this study is a six-gene classifier composed of *CD27*, *KIR3DL2*, *TOX*, *SATB1*, *CD7* and *DPP4* (*CD26*) that distinguished malignant CTCL clones from benign inflammatory expansions. The panel combines canonical CTCL markers (*CD7*, *DPP4*/CD26, *KIR3DL2* and *TOX*) with *CD27* and *SATB1*, which emerged from the clone-level analysis rather than from prior selection. SATB1 loss has been reported in early mycosis fungoides by immunohistochemistry,^105^ whereas CD27 retention has not previously been used to discriminate malignant from benign clonal expansion. These markers have been proposed individually for discriminating CTCL from inflammatory dermatoses by immunohistochemistry, flow cytometry or bulk mRNA measurement.^54,83,105–107^ Here, their discriminatory value was assessed at the resolution of individual clones. *CD27* was retained in malignant clones and lost in expanded AD clones, and it carried the largest weight in the model. In chronic AD, persistent antigen exposure drives terminally differentiated Th2/Th2A effector cells that lose CD27 (CD4+CD45RO+CD27-).¹⁰⁸ In contrast, malignant CTCL clones kept CD27 while also expressing its ligand, CD70—a known CTCL marker included in our composite score (Figure 1e).⁵³ This points to a less differentiated, central-memory-like state with active CD27–CD70 survival signaling rather than effector exhaustion. However, CD27 retention is not a universal feature of CTCL,¹⁰⁹ and our cohort is enriched for Sézary syndrome and erythrodermic disease. Because CD27 was not elevated above library-matched reference cells in any CTCL group, our classifier detects the retention of CD27 relative to benign clonal expansion. The six-gene model reached an AUROC of 0.978, compared with 0.772 for *CD7* alone, and its performance was maintained in clones downsampled to five cells.

In conclusion, single-cell clonal analysis does not support the hypothesis that clonally expanded T cells in AD represent a pre-malignant continuum toward CTCL. Within the detection limits of this study, expanded AD clones are differentiated type-2/type-22 effectors without the genomic instability or transcriptional program of malignant CTCL. In clinically ambiguous cases, the six-marker clone-level classifier warrants prospective evaluation as a means to exclude MF mimicking AD before immunosuppressive therapy is started.

## Acknowledgments

This work was supported by a grant from the Canadian Dermatology Foundation.

## Authorship Contributions

Conceptualization: RG, VP; Data Curation: RG; Formal Analysis: RG; Investigation: RG; Methodology: RG; Writing - Original Draft Preparation: RG; Writing - Review and Editing: RG, VP.

## Abbreviations

AD: atopic dermatitis
AUROC: area under the receiver operating characteristic curve
CIE: chronic inflammatory erythroderma
CTCL: cutaneous T-cell lymphoma
eCTCL: erythrodermic cutaneous T-cell lymphoma
HC: healthy control skin
MF: mycosis fungoides
PSO: psoriasis
SS: Sézary syndrome
TCR: T-cell receptor
TRM: tissue-resident memory T cell
UMI: unique molecular identifier

