## Supplementary Figures for "Expanded T-cell clones in atopic dermatitis lack the malignant program of cutaneous T-cell lymphoma"

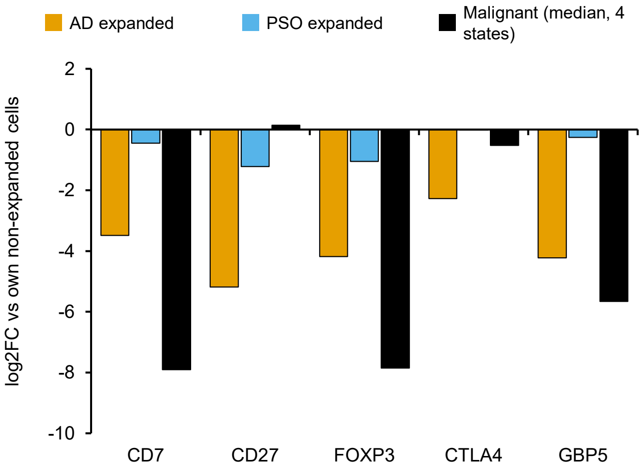


**Supplementary Figure S1. Genes separating atopic dermatitis from psoriasis expansion** Pseudobulk log2 fold changes (PyDESeq2; expanded vs. non-expanded cells within the same condition) for genes that differ significantly between atopic dermatitis (AD) and psoriasis (PSO) expansion (AD-vs.-PSO interaction $p\_adj < 0.05$), shown alongside the median of the four malignant states (MF, SS, and eCTCL skin and blood; values below −10 truncated). AD expanded clones lose *CD7*, *FOXP3*, *CTLA4*, and *GBP5,* mirroring malignant clones, as well as *CD27*, which malignant clones retain; PSO expanded clones show minimal change. Hallmark IL-2/STAT5 signaling activity is lower in AD than in PSO expansion (score −3.1, $q = 0.12$).

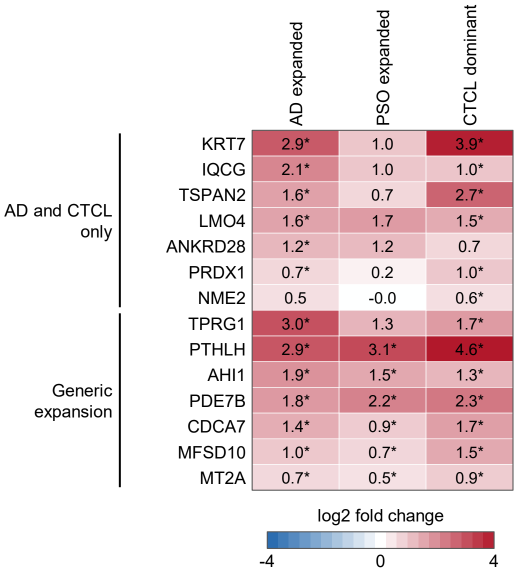



**Supplementary Figure S2. Genes induced in both atopic dermatitis expansion and CTCL dominant clones**
Heatmap of the 14 genes upregulated in both AD expanded clones and CTCL dominant clones (decontX-corrected counts). Seven genes are specific to AD and CTCL (not induced in PSO or HC expansion; top), whereas the remaining seven are shared with generic clonal expansion (bottom). Values represent log2 fold changes; asterisks indicate $p\_adj < 0.05$.

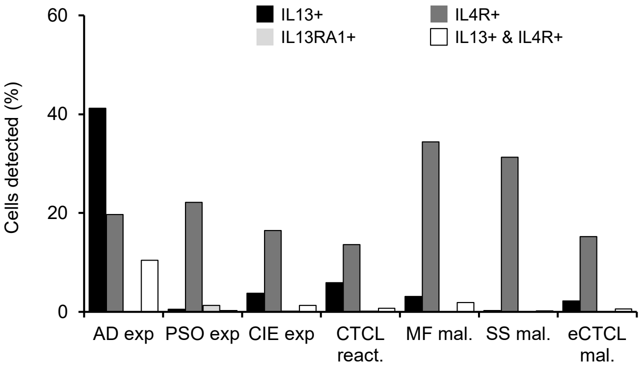


**Supplementary Figure S3. Cytokine-receptor co-detection in expanded clones** Percentage of expanded cells with detected transcripts for *IL13*, *IL4R*, *IL13RA1*, and co-expressed *IL13*/*IL4R*. AD expanded cells express *IL13* (41% of cells) without detectable *IL13RA1*, consistent with paracrine signaling. *IL13RA1* and *IL13RA2* are essentially absent across all T-cell subsets.

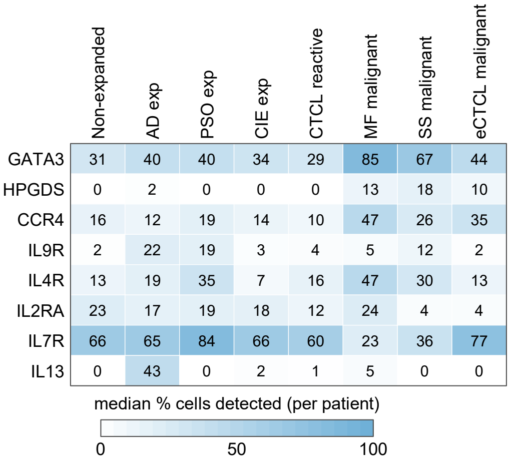

| | Non-expanded | AD exp | PSO exp | CIE exp | CTCL reactive | MF malignant | SS malignant | eCTCL malignant |
| --- | --- | --- | --- | --- | --- | --- | --- | --- |
| GATA3 | 31 | 40 | 40 | 34 | 29 | 85 | 67 | 44 |
| HPGDS | 0 | 2 | 0 | 0 | 0 | 13 | 18 | 10 |
| CCR4 | 16 | 12 | 19 | 14 | 10 | 47 | 26 | 35 |
| IL9R | 2 | 22 | 19 | 3 | 4 | 5 | 12 | 2 |
| IL4R | 13 | 19 | 35 | 7 | 16 | 47 | 30 | 13 |
| IL2RA | 23 | 17 | 19 | 18 | 12 | 24 | 4 | 4 |
| IL7R | 66 | 65 | 84 | 66 | 60 | 23 | 36 | 77 |
| IL13 | 0 | 43 | 0 | 2 | 1 | 5 | 0 | 0 |



**Supplementary Figure S4. Th2 identity and cytokine-receptor gene expression.** Median per-patient percentage of cells with ≥ 1 count across non-expanded, expanded inflammatory, CTCL-reactive, and malignant T-cell states. Malignant cells express *GATA3*, *HPGDS*, *CCR4*, and *IL9R*, and lose *IL2RA* and *IL7R*. *IL4R* expression in malignant cells does not exceed that of AD expanded clones.

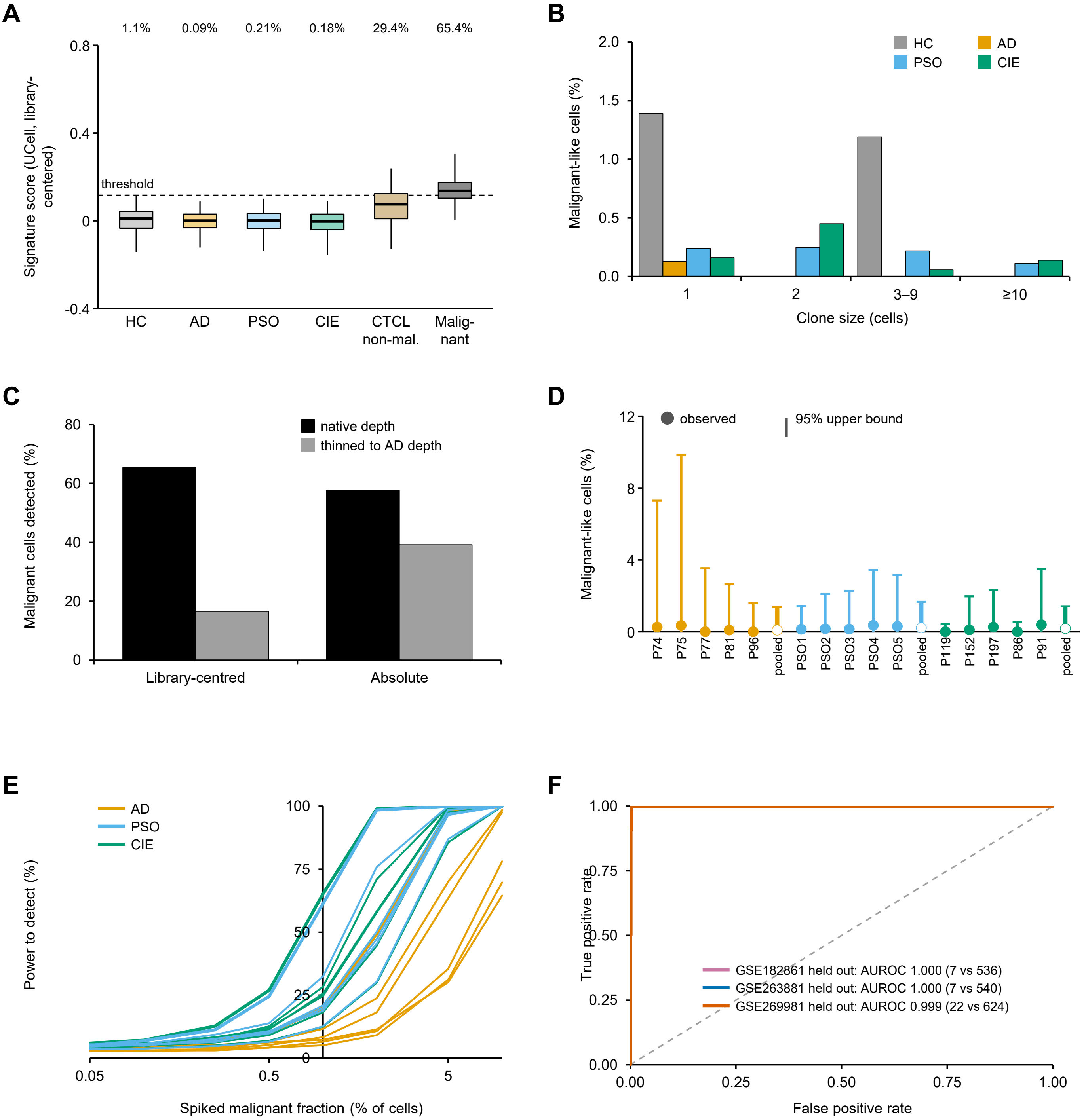



**Supplementary Figure S5 Absence of a malignant-like T-cell population in atopic dermatitis or psoriasis.** **(A)** Consensus malignant signature score (UCell UP minus DOWN, centered on the median of each library’s singleton clones) in CD4+ αβ T cells from HC ($n = 641$ cells), AD ($n = 3,378$), PSO ($n = 18,763$), CIE ($n = 20,688$), non-malignant CTCL ($n = 49,514$), and malignant CTCL ($n = 50,777$). Boxes represent the interquartile range (IQR), bars show medians, and whiskers span the 1st–99th percentiles. The dashed line marks the classification threshold (0.116; maximum of the HC 99th percentile and malignant 25th percentile), with percentages of cells above threshold indicated (malignant: 65.4%; HC false-positive rate: 1.09%). **(B)** Percentage of malignant-like cells stratified by clone size class; no AD clone with ≥ 3 cells contains malignant-like cells. **(C)** Detection sensitivity for known malignant cells at native sequencing depth and following binomial thinning of UMI counts to median AD depth. **(D)** Observed fraction of malignant-like cells (dots) and one-sided 95% upper bound of the true malignant fraction after sensitivity adjustment at AD depth (lines), shown per patient and pooled. The pooled AD upper bound is 1.38% (3,378 cells; excess over HC false-positive rate, $P = 1.00$). **(E)** Statistical power to detect a spiked malignant cell population (thinned to each patient’s depth) above the HC false-positive rate across spiked fractions (one line per patient). A 10-cell clone is detected with 22% power. **(F)** Leave-one-cohort-out validation with the signature re-derived without the held-out CTCL study. Clone-level ROC curves (mean score of clones with ≥ 5 cells) distinguish held-out malignant clones from all benign expanded clones; although the absolute threshold did not transfer to GSE269981 (cell sensitivity 0.14), ranking was preserved.

**A**

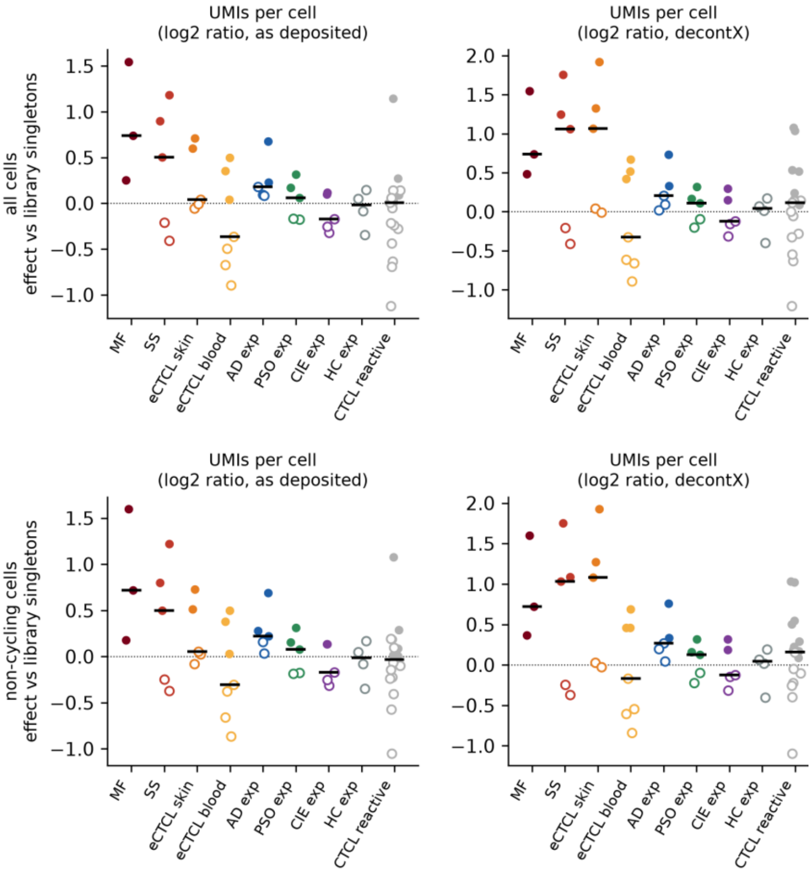


**B**

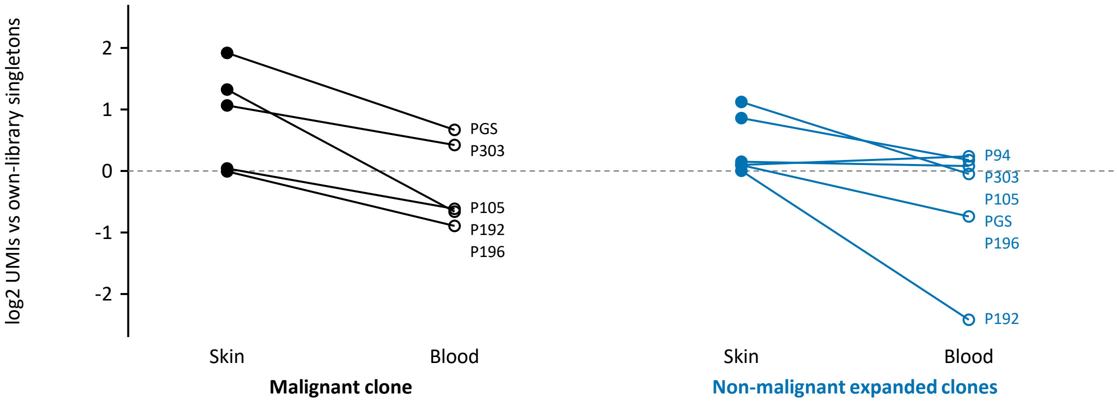


**Supplementary Figure S6. Hypertranscription in expanded T-cell clones. (A)** Total UMIs per cell for each malignant clone and benign expanded clone (≥ 3 cells), expressed as fold change relative to singleton CD4+ T cells within the same 10x library (clone size 1, malignant TRB lineage excluded). Per-library linear models on log2 decontX counts were adjusted for cell-cycle phase, S and G2M scores, and an activation score. Each dot represents one patient (filled if $p < 0.05$ within the library). Median fold changes: malignant skin 2.09 (IQR 1.03–2.50; 9 of 13 patients elevated, Wilcoxon $p = 0.006$), AD 1.15, PSO 1.08, CIE 0.92, HC 1.03, CTCL-reactive 1.08, and eCTCL blood 0.80. Restricting to non-cycling cells yields a 2.05-fold increase in malignant skin ($p = 0.008$). Adding the decontX contamination fraction as a covariate yields 1.42-fold ($p = 0.027$) and is shown as a conservative sensitivity analysis, as it over-adjusts when endogenous mRNA rises. Two of five SS patients carry malignant clones with fewer UMIs than their singletons (0.86- and 0.73-fold).

**(B)** Paired skin and blood libraries from eCTCL patients: relative to singletons, malignant clones are higher in skin than in blood (+0.89 log2; 5 of 5 patients, paired *t*-test $p = 0.012$), as are non-malignant expanded clones from the same patients (+0.76 log2; 5 of 6 patients), yielding a non-significant difference-in-differences of +0.05 log2 ($p = 0.78$). This compartment shift reflects lower counts in dissociated skin singletons (median ~2,000 UMIs) compared with blood singletons (~3,600 UMIs). Data represent 94,669 CD4+ αβ T cells with paired TCRs across 58 libraries and 39 patients (libraries averaged per patient). No between-group contrast passes FDR correction (lowest $q = 0.31$).

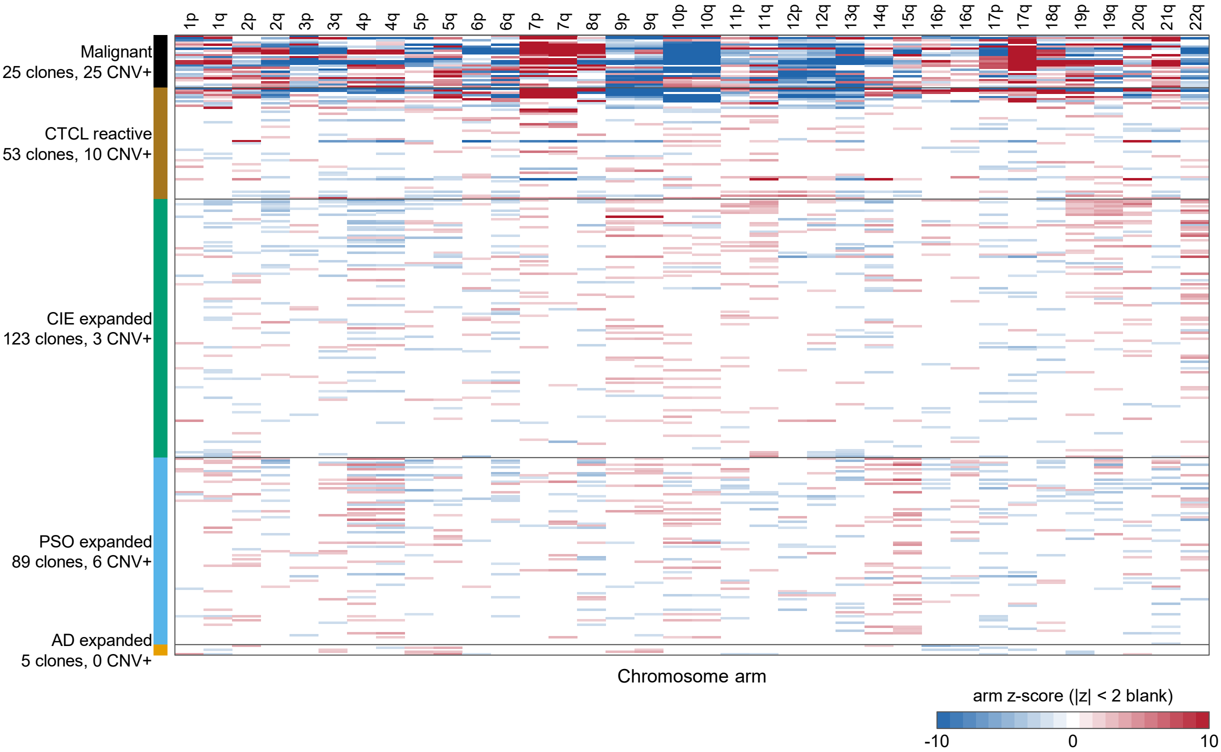


**Supplementary Figure S7. Arm-level copy-number profiles of all clones.** Arm-level copy-number $z$-scores (infercnvpy on decontX counts, excluding activation and cell-cycle genes) for every malignant clone (top rows; null: non-expanded cells matched for cycling and activation tertiles) and every benign expanded clone with ≥ 10 cells (null: library-matched singletons, lineage cells excluded). Values with $|z| < 2$ are left blank. Copy-number-positive rates across all clone sizes: malignant 25/25, CIE 3/495, PSO 6/515, AD 0/57, HC 0/22, and CTCL-reactive 10/407. Only five AD clones reach ≥ 10 cells.

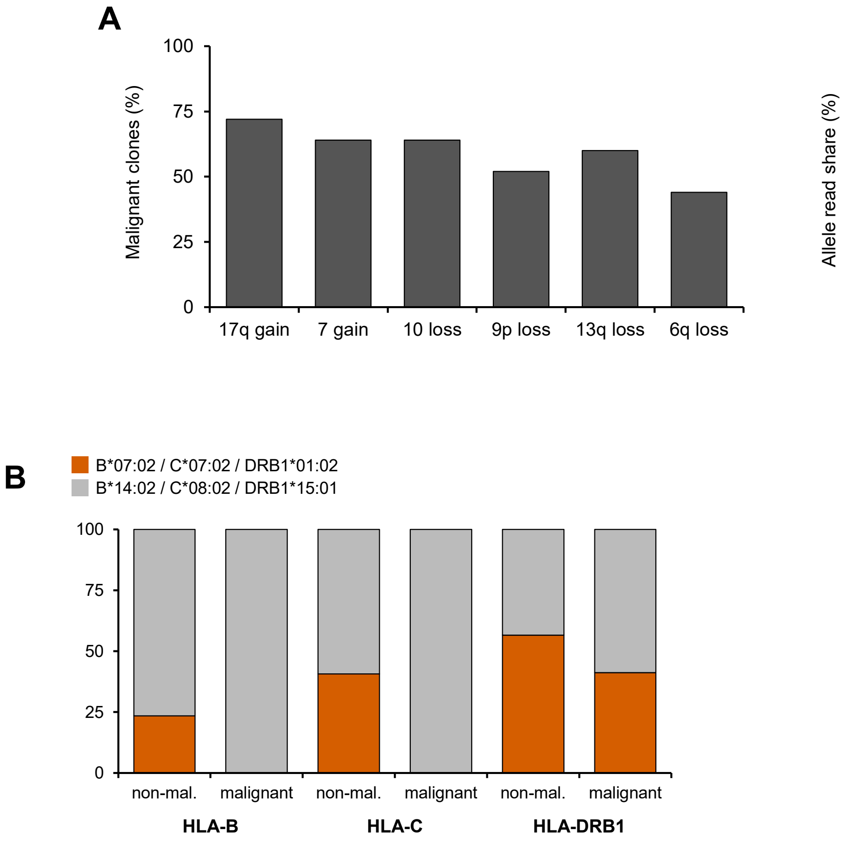


**Supplementary Figure S8. Recurrent arm-level events and HLA class I loss.**
**(A)** Frequency of recurrent arm-level copy-number events across malignant clones ($|z| \geq 4$).
**(B)** Allele-specific HLA typing of SS patient HLA22 (T1K on 5′ reads split by cell barcode). Non-malignant cells are heterozygous at *HLA-B*, *HLA-C*, and *HLA-DRB1*, whereas malignant cells have lost the *B*07:02–C*07:02* haplotype while retaining both *DRB1* alleles.

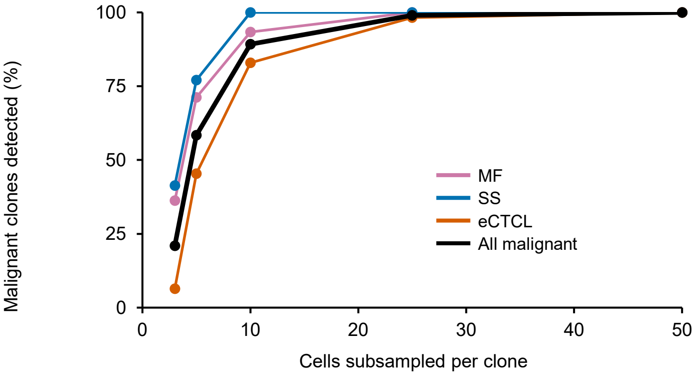


**Supplementary Figure S9. Copy-number detection power as a function of clone size.** Detection sensitivity when malignant clones are subsampled to $n$ cells against a matched null: 89% at 10 cells and 21% at 3 cells. Consequently, most AD clones (median size 4 cells) fall below the copy-number detection limit.

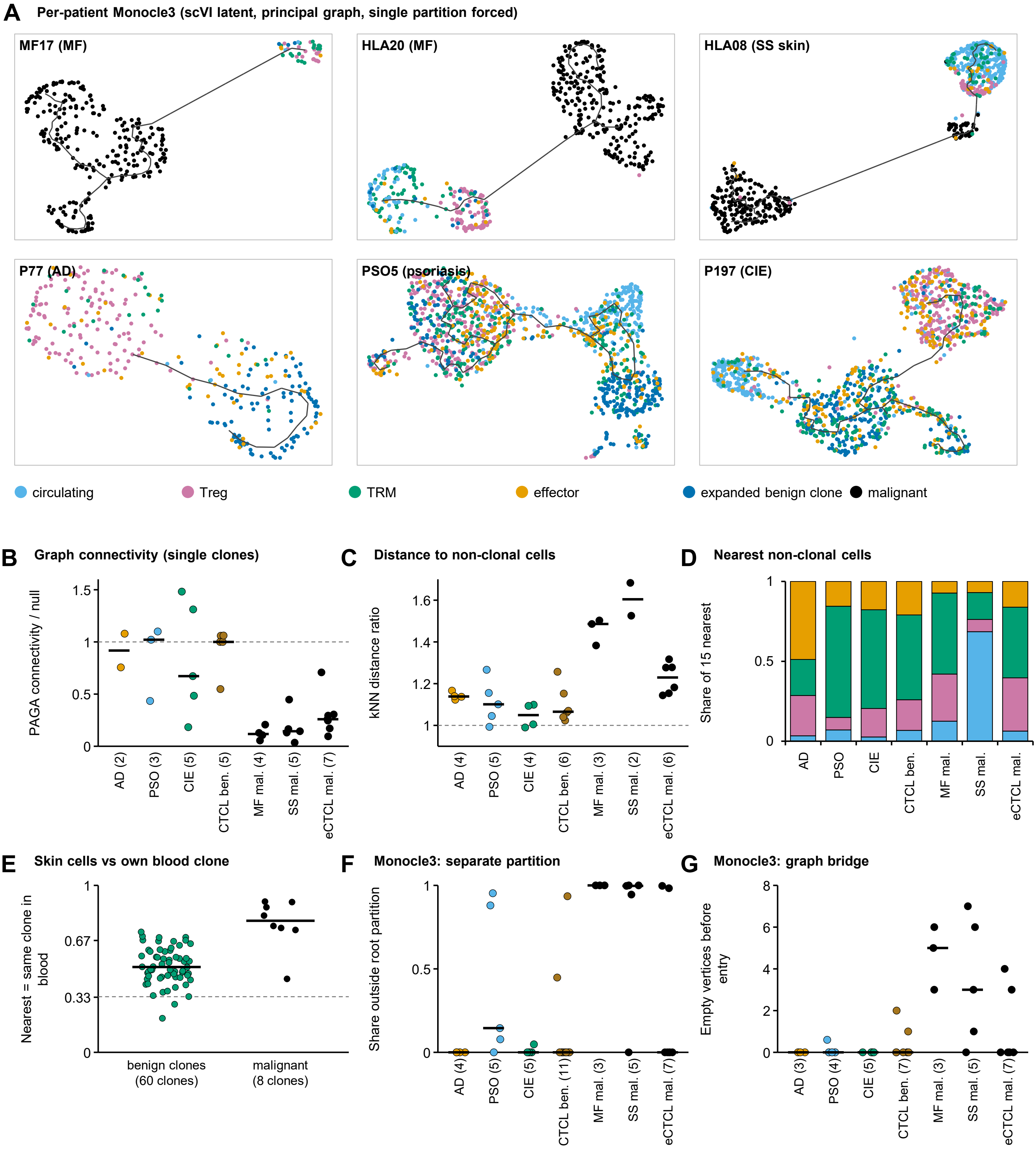



**Supplementary Figure S10. Trajectory inference** Monocle 3 partitions and pseudotime computed in the scVI latent space (and after align_cds), rooted in naive cells from HC and AD donors. Malignant clones occupy an isolated partition in 9 of 15 patients (vs. 3 of 26 benign), with graph connectivity at 0.17 of the matched benign baseline ($P = 2 \times 10^{-5}$). In contrast, AD clones connect to inflammatory effector populations, and PSO and CIE clones connect to tissue-resident memory (TRM) populations. Bottom panels show CytoTRACE 2 potency per clone relative to library-matched reference cells at native and 2,000-UMI depths.

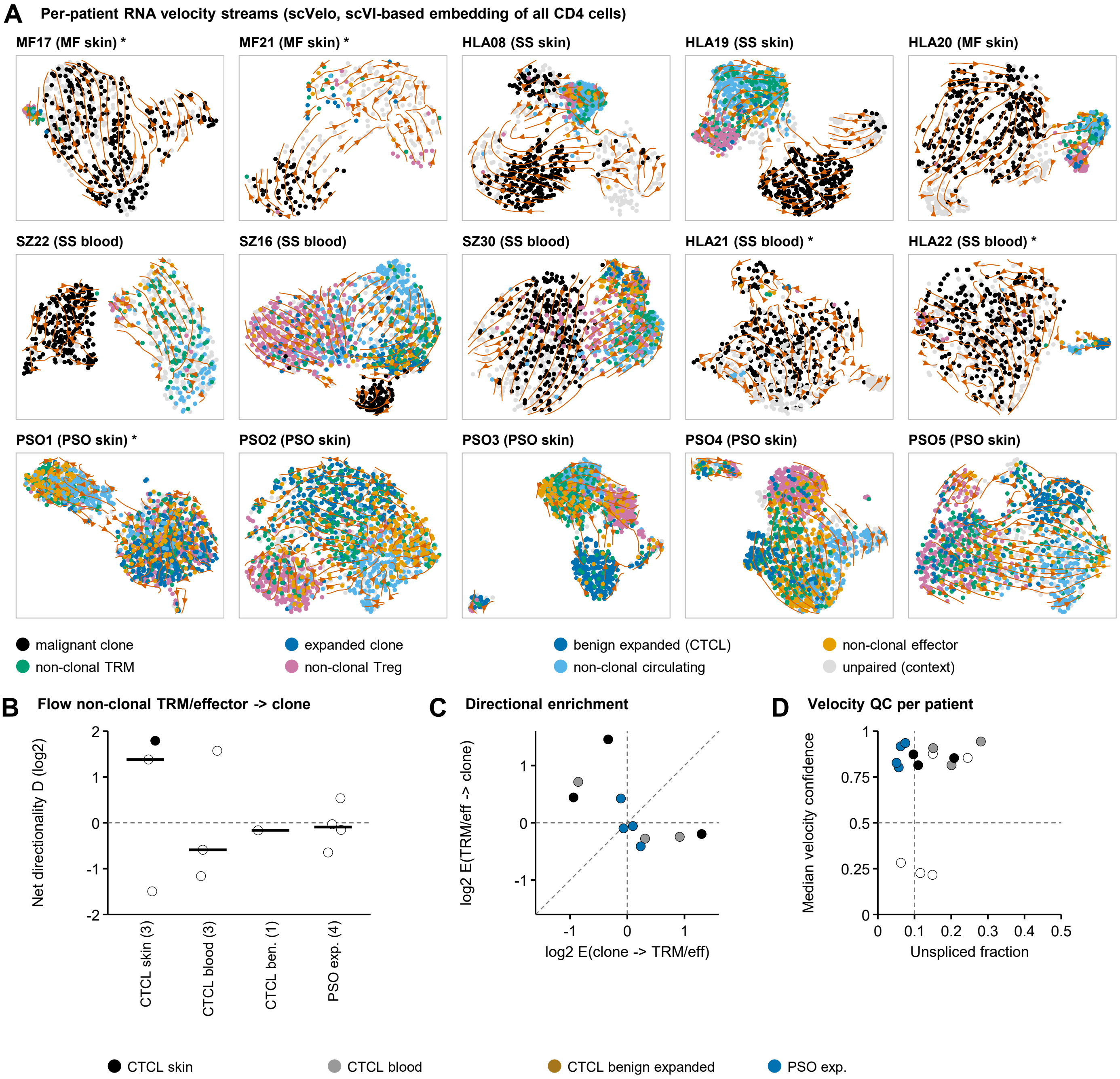



**Supplementary Figure S11. RNA velocity analysis.** scVelo and CellRank analysis of CTCL and PSO samples with recoverable raw reads. There is no consistent transcriptional inflow from non-clonal cells into malignant clones (3 of 6 patients, $P = 0.56$) or PSO clones (CTCL vs. PSO, $P = 0.91$). Unspliced read fractions are low (5–8%) in PSO libraries. AD and HC samples (GSE269981) lack deposited raw reads and could not be analyzed..

**TRA TRAV26-1**

| | | | | | | | | | | | | |
|---|---|---|---|---|---|---|---|---|---|---|---|---|
| P105 (eCTCL) | C | I | V | R | V | N | T | D | K | L | I | F |
| HLA22 (SS) | C | I | V | R | V | N | T | D | K | L | I | F |

| | |
|---|---|
| P105 nt | T G C A T C G T C A G A G T C A A C A C C G A C A A G C T C A T C T T T |
| HLA22 nt | T G C A T C G T C A G A G T T A A C A C C G A C A A G C T C A T C T T T |

*1 nucleotide difference(s); amino-acid identity 12/12*

**TRB TRBV11-3 TRBJ2-5**

| | | | | | | | | | | | | | |
|---|---|---|---|---|---|---|---|---|---|---|---|---|---|
| P105 (eCTCL) | C | A | S | S | L | **T** | G | G | E | T | Q | Y | F |
| HLA22 (SS) | C | A | S | S | L | **S** | G | G | E | T | Q | Y | F |

| | |
|---|---|
| P105 nt | T G T G C C A G C A G C T T G A C A G G G G G A G A G A C C C A G T A C T T C |
| HLA22 nt | T G T G C C A G C A G C T T A T C A G G G G G G G A G A C C C A G T A C T T C |

*3 nucleotide difference(s); amino-acid identity 12/13*

Cells: P105 1186 (skin + blood), HLA22 5488 (blood); paired TCRdist 9. HLA22: A*02:01, B*07:02/14:02, C*07:02/08:02, DRB1*01:02/15:01.

**Supplementary Figure S12. A convergent malignant receptor in two unrelated patients.** Patients P105 (eCTCL, GSE269981) and HLA22 (SS, GSE263881) share an identical TRAV26-1 CDR3α amino-acid sequence and a TRBV11-3/TRBJ2-5 CDR3β sequence differing by a single residue (highlighted). Both chains are encoded by distinct nucleotide sequences, supporting convergent recombination and ruling out cross-sample contamination.

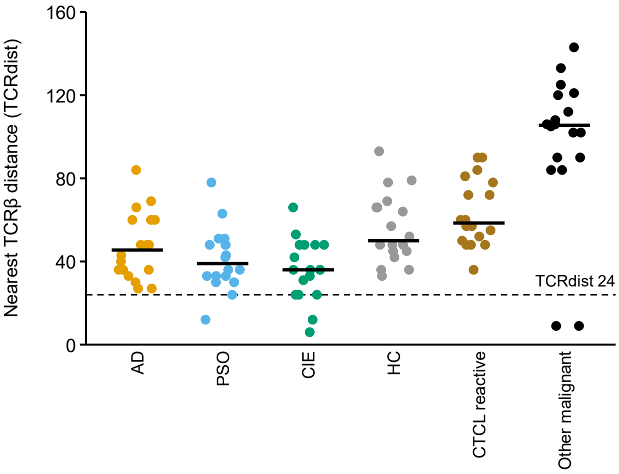


**Supplementary Figure S13. Receptor distance between malignant lineages and inflammatory repertoires.** Nearest TCRβ distance (TCRdist) from each malignant lineage ($n = 18$) to all clonotypes from other patients, stratified by condition (bars indicate medians). No AD clonotype lies within TCRdist 24 of a malignant receptor (minimum distance: 27), whereas isolated PSO and CIE clonotypes do (minima: 12 and 6). Malignant receptors are no closer to AD clonotypes than size-matched non-expanded clonotypes (mean percentile vs. null: 0.44; Wilcoxon $P = 0.38$). The shortest malignant-to-malignant distance occurs between P105 and HLA22.

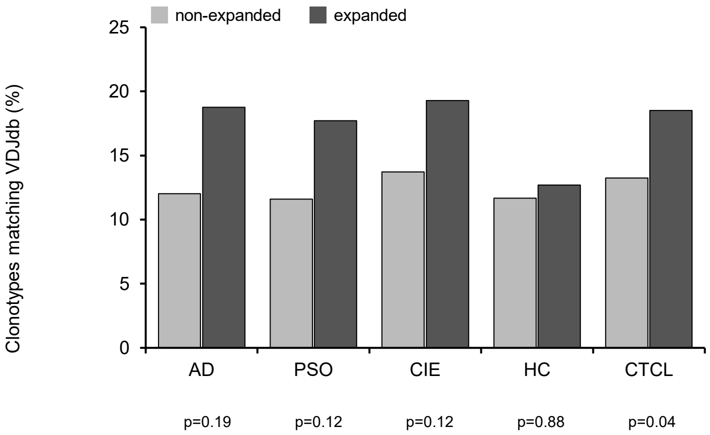


**Supplementary Figure S14. Database-annotated antigen specificity of expanded clonotypes.** Median per-patient percentage of expanded versus non-expanded clonotypes matching VDJdb entries (TCRdist $\leq 12$, any antigen; Wilcoxon signed-rank $P$ values shown per condition). Malignant clonotypes have no exact VDJdb matches; 5 of 46 match within TCRdist 12 (cytomegalovirus-annotated entries with VDJdb confidence score 0, P192 lineage).
